# Structural connectivity of the human auditory thalamo-amygdala pathway is associated with the processing of environmental sounds and the affective relevance of their spectral properties

**DOI:** 10.64898/2026.12.11.773222

**Authors:** Emmanouela Kosteletou-Kassotaki, Martina T. Cinca-Tomás, Debora Lombardo, Mara Cean, Judith Domínguez-Borràs

## Abstract

Rapid processing of affectively salient sounds is essential for survival and may rely on acoustic features. We recently identified a subcortical auditory pathway directly connecting the medial geniculate nucleus (MGN) of the thalamus to the basolateral amygdala (BLA) in humans, whose structural connectivity is associated with fear-related responses. However, whether this direct pathway is involved in the affective processing of naturalistic sounds and the affective impact of their acoustic properties remains unknown. Here, we investigated whether individual differences in MGN-BLA structural connectivity are associated with amygdala responses to aversive or neutral environmental sounds and human vocalizations, as well as with the affective significance of their acoustic features. We combined diffusion-weighted imaging, functional magnetic resonance imaging (fMRI), acoustic analyses, and behavioral ratings in 35 healthy participants of either sex. Greater left MGN-BLA structural connectivity was differentially associated with amygdala responses to neutral versus aversive environmental sounds, with no significant associations for human vocalizations. Notably, greater connectivity in this pathway was associated with a stronger relationship between auditory spectral centroid and perceived arousal for aversive versus neutral environmental sounds. In contrast, structural connectivity of a control thalamocortical pathway connecting MGN to primary auditory cortex showed no corresponding neural or behavioral associations. Together, these findings provide first evidence implicating the human auditory thalamo-amygdala “low road” in the processing of environmental sounds and the affective significance of their spectral properties. The results shed light on the function of this evolutionarily conserved pathway and its potential link to biologically relevant acoustic cues in real-world sounds.

## Introduction

The brain possesses an evolutionarily conserved capacity to efficiently detect threat, an essential mechanism for survival. In non-human animals, anatomical and functional evidence has characterized a subcortical auditory pathway connecting the medial geniculate nucleus (MGN) of the thalamus to the basolateral amygdala (BLA), with a critical role in auditory fear processing (Aggleton et al., 1980; Bordi & LeDoux, 1994; LeDoux et al., 1984, 1990). This ‘neural shortcut’ has been proposed as an auditory counterpart of a visual colliculo-pulvinar-amygdala pathway described in humans, which supports automatic and coarse processing of affective information while bypassing primary visual cortex (Celeghin et al., 2015; Domínguez-Borràs & Vuilleumier, 2022; LeDoux, 1996; McFadyen et al., 2020).

In the auditory domain, we recently provided evidence for an analogous thalamo-amygdala pathway in humans. Using diffusion-weighted imaging (DWI), we identified a subcortical tract connecting the inferior colliculus to the BLA via the MGN, whose structural properties were associated with auditory abilities and individual fearfulness (Kosteletou-Kassotaki et al., 2026a, 2026b). Furthermore, individual differences in MGN-BLA structural connectivity were associated with amygdala responses to fear-conditioned sounds characterized by rapid amplitude modulations (Cinca-Tomás et al., 2026). This raises the question of whether the affective function of the human MGN-BLA pathway extends to real-world sounds and, importantly, relates to their acoustic properties. Indeed, while sounds can acquire emotional meaning through associative learning, certain acoustic properties of naturalistic sounds may intrinsically contribute to their affective significance (Arnal et al., 2015; Kumar et al., 2008, 2012; Trevor et al., 2020). This acoustic-affective association may have been shaped through evolution to facilitate detection of biologically salient signals (Arnal et al., 2015; Aubé et al., 2014; Kumar et al., 2008; Weninger et al., 2013). In this context, environmental scraping sounds (e.g., scratching a chalkboard) and human fearful vocalizations represent two categories of naturally affective sounds with distinctive acoustic properties of potential neurobiological relevance. Environmental scraping sounds are highly unpleasant stimuli, characterized by prominent spectral components at relatively high frequencies (approximately 2500-5500 Hz; Kumar et al., 2008, 2012). Their spectral characteristics can be described using spectral centroid, reflecting the center of gravity of the sound spectrum. In turn, human fearful vocalizations are alarming sounds often associated with acoustic ‘roughness’, a perceptual quality related to rapid temporal modulations (Arnal et al., 2015, 2019; Trevor et al., 2020). The acoustic properties of these sounds have been linked with both subjective emotional evaluation and amygdala activity (Arnal et al., 2015; Kumar et al., 2012). Notably, animal evidence suggests that neurons in auditory thalamic regions giving rise to thalamo-amygdala projections may be sensitive to similar spectrotemporal characteristics (Bordi & LeDoux, 1994; Stein & Talcott, 1999; Winer & Morest, 1983). Together, these findings suggest that the human auditory thalamo-amygdala pathway may contribute to the affective evaluation of naturalistic sounds and, specifically, that its functional relevance may relate to the affective significance of their acoustic properties. However, this possibility remains untested. Here, we investigated whether individual differences in MGN-BLA structural connectivity are associated with affective responses to naturalistic environmental sounds and human vocalizations, as well as with the emotional significance of their acoustic properties. We combined DWI tractography, functional magnetic resonance imaging (fMRI), acoustic analyses, and behavioral ratings in 35 healthy participants. During fMRI, participants listened to environmental scraping sounds and fearful vocalizations, alongside their neutral counterparts (birds, water, neutral voices). First, we examined amygdala responses to the sounds, hypothesizing that individual differences in MGN-BLA structural connectivity would be associated with differential responses to aversive versus neutral stimuli. Second, we examined whether their characteristic acoustic properties (spectral centroid and roughness) were associated with perceived valence and arousal in participants. Finally, we investigated whether such acoustic-affective relationships varied with individual MGN-BLA structural connectivity. As an anatomical control, we examined the auditory thalamocortical pathway connecting the MGN to primary auditory cortex (PAC), to determine whether these associations were also present in a pathway that does not directly project to the amygdala.

## Methods

### Subjects

A total of 35 healthy, right-handed volunteers (19 females; mean age = 24,9 ± 5,5 years; range = 18-39) participated in the study. All had normal hearing ability and no history of major medical, neurological, or psychiatric disorders. The study was approved by the Ethics Committee of the University of Barcelona (RB00003099 - CER042405) and conducted in accordance with the Code of Ethics of the World Medical Association (Declaration of Helsinki). Before participation, all individuals provided written informed consent and received monetary compensation for their involvement.

### MRI data acquisition

Whole-brain MRI data were acquired on a 3T Philips Ingenia CX scanner equipped with a 32-channel whole-head coil at Barcelonaβeta Brain Research Center (BBRC). The imaging protocol included high-resolution structural T1-weighted (T1w) scans, functional MRI (fMRI), and diffusion-weighted imaging (DWI) sequences. The T1-weighted structural images were obtained using a Turbo Field Echo (TFE) sequence with the following parameters: repetition time (TR) = 9.9 ms, echo time (TE) = 4.6 ms, flip angle (FA) = 8°, field of view (FoV) = 240 mm, voxel size = 0.9 mm isotropic, and 200 slices. The functional MRI scans were acquired with TR = 2660 ms, TE = 33 ms, FA = 80°, FoV = 240 mm, voxel size = 1.8 mm isotropic, and 66 slices with a 0.36 mm inter-slice gap. A multiband acceleration factor of 2 was applied to shorten acquisition time. For the diffusion-weighted imaging, a total of 108 volumes were acquired in the anterior-to-posterior phase-encoding direction. This included 96 diffusion-weighted directions distributed across multiple b-values: 8 directions at b = 500 s/mm², 8 at b = 1000 s/mm², 16 at b = 2000 s/mm², and 64 at b = 3000 s/mm². Additionally, 12 non-diffusion-weighted (b = 0 s/mm²) images were included in the main acquisition. For distortion and motion correction, two extra b = 0 s/mm² images were acquired with opposite phase-encoding directions (anterior-to-posterior and posterior-to-anterior). DWI acquisition parameters for both the diffusion-weighted and b0 images were as follows: TR = 7463 ms, TE = 89 ms, FA = 90°, voxel size = 1.65 mm isotropic, 81 slices with no gap, and a multiband acceleration factor of 3.

### Stimuli and task

The fMRI experiment consisted of an auditory block-design task during which participants were instructed to passively listen to a series of sounds. The stimulus set comprised two categories of naturalistic affective sounds that have previously been associated with amygdala response (Arnal et al., 2015; Domínguez-Borràs et al., 2019; Kumar et al., 2012), together with their corresponding neutral sounds. The first category consisted of environmental scraping sounds (e.g., a knife scraping against a bottle or chalk scraping on a blackboard; Environmental-aversive) and their neutral counterparts (e.g., birdsongs and running water; Environmental-neutral), derived from a previously collected dataset used in Ringer et al., (2024). Neutral stimuli were selected based on the criteria of maximizing differences regarding the dominant spectral and temporal modulation frequencies in the modeled auditory representations, between the two emotional conditions. This category included nine different Environmental-aversive and nine different Environmental-neutral stimuli, each presented twice per block. The second category consisted of human fearful (Voice-aversive) and neutral human vocalizations (Voice-neutral) derived from the Audio, Speech and Vision Processing Lab Emotional Sound Database (ASVP-ESD; Landry et al., 2020). Six different Voice-aversive and six different Voice-neutral stimuli were used, equally distributed across speaker sex (three female and three male vocalizations) to avoid potential gender-related biases, with each stimulus presented three times per block. The experiment therefore comprised four conditions (Environmental-aversive, Environmental-neutral, Voice-aversive, Voice-neutral), with 90 trials per condition distributed across five blocks. All stimuli had a duration of 750 ms, a sampling rate of 44.1 kHz, and were root mean square (RMS) normalized. Stimuli were delivered binaurally and were individually calibrated for each participant to be clearly audible inside the MRI scanner (mean presentation level: 20 dB SPL above hearing threshold). To counterbalance the presentation order of the stimulus categories, 17 of the 35 participants listened to the environmental sounds first, whereas the remaining participants listened to the voices first.

Following completion of the MRI experiment, participants were asked to listen to the same sounds in an out-of-scanner setting and rate each stimulus in terms of arousal and valence using a 5-point Likert scale. Valence ratings ranged from 1 (very positive) to 5 (very negative), whereas arousal ratings ranged from 1 (low arousal) to 5 (high arousal).

### Data analysis

#### Diffusion MRI processing

##### Diffusion MRI preprocessing

Preprocessing of diffusion-weighted images was performed using functions from the MRtrix3 software. First, denoising was conducted using the dwidenoise function, which applies patch-based principal component analysis grounded in random matrix theory to exploit data redundancy (Cordero-Grande et al., 2019; Veraart et al., 2016). Rician background noise was subsequently removed using mrcalc. Gibbs ringing artifacts were corrected with mrdegibbs (Kellner et al., 2016). Susceptibility-induced distortions and motion artifacts were corrected using FSL’s topup and eddy tools (Smith et al., 2004), integrated via the dwifslpreproc function. B1 field inhomogeneity correction was performed using dwibiascorrect, and a brain mask was generated with dwi2mask to constrain subsequent analysis to brain tissue.

We estimated response functions for grey matter, white matter, and cerebrospinal fluid (CSF) using the multi-shell multi-tissue constrained spherical deconvolution (MSMT-CSD) algorithm for each participant (Jeurissen et al., 2014). Using these response functions, we then produced individual multi-tissue fiber orientation distribution functions (fODFs) with the MSMT-CSD algorithm, which represent possible fiber directions with corresponding weights in each voxel. Finally, we performed joint bias field correction and global intensity normalization of the multi-tissue compartment parameters using the mtnormalise command in MRtrix3.

##### Regions of interest (ROI) definition

ROI definition involved processing each subject’s T1w anatomical image to obtain the ROIs for tractography. This process takes as input the subject’s T1w image and predefined ROIs in MNI space, and outputs a segmented T1w image along with the ROIs in individual subject T1w space. Cortical and subcortical segmentation of the T1-weighted (T1w) anatomical images was performed using Freesurfer (http://surfer.nmr.mgh.harvard.edu/). The medial geniculate nucleus (MGN) ROI was extracted using FreeSurfer’s thalamic segmentation module, which utilizes a probabilistic atlas derived from histological data and high-resolution ex vivo MRI (Iglesias et al., 2018). The basolateral amygdala (BLA) ROI was defined using the amygdala segmentation developed by Saygin et al., (2017), also implemented in FreeSurfer. The lateral, basal, and accessory basal subregions were combined to form a single BLA ROI. Additionally, a whole amygdala (AMY) ROI was extracted using Freesurfer’s automated subcortical segmentation. For the anatomical control analysis of the thalamocortical auditory pathway, we retained the same MGN ROI used to reconstruct the MGN-BLA pathway and extracted an additional ROI corresponding to the primary auditory cortex (PAC) in individual subject space, using the Destrieux cortical parcellation atlas implemented in FreeSurfer. To improve the neuroanatomical specificity of tract reconstruction, exclusion ROIs were applied based on the anatomical location and expected connectivity of the MGN-BLA and MGN-PAC pathways. These exclusion criteria were informed by initial visual inspection and are detailed in Table 1. Subject-specific anatomical ROIs were transformed from FreeSurfer anatomical space into native diffusion space using a rigid-body boundary-based registration (FSL FLIRT/BBR), allowing their use as seed, inclusion and exclusion masks for tractography.

**Table 1:** Tracts and the parameters used to identify them.

| Tract | Inclusion ROI 1 | Inclusion ROI 2 | Exclusion ROIs |
|---|---|---|---|
| MGN - BLA | MGN | BLA | PuA, PuM, PuL, PuI, MD, AV, VA, LD, VPL |
| MGN - PAC | MGN | PAC | MTG, ITG |

Abbreviations: MGN = medial geniculate nucleus, BLA = basolateral amygdala, PuA = anterior pulvinar, PuM = medial pulvinar, PuL = lateral pulvinar, PuI = inferior pulvinar, MD = mediodorsal nucleus, AV = anteroventral nucleus, VA = ventral anterior nucleus, LD = laterodorsal nucleus, VPL = ventral posterolateral nucleus, PAC = primary auditory cortex, MTG = middle temporal gyrus, ITG = inferior temporal gyrus

##### Diffusion MRI analysis

Diffusion MRI tractography was conducted using MRtrix3, leveraging both the preprocessed DWI data and anatomically defined ROIs to reconstruct the MGN-BLA pathway bilaterally. We specifically focused on the MGN-BLA segment of the previously identified colliculo-geniculo-amygdala pathway (Kosteletou-Kassotaki et al., 2026a), given its anatomical relevance as a direct link between the auditory thalamus and the amygdala, and its previously demonstrated association with auditory fear processing in humans (Cinca-Tomás et al., 2026). Whole-brain tractograms were first generated using the iFOD2 probabilistic tractography algorithm, seeding 10 million streamlines with a fiber orientation distribution (FOD) amplitude cutoff of 0.06. To reduce the incidence of false positive and prematurely terminated streamlines, we employed the Anatomically Constrained Tractography (ACT) framework using a five-tissue-type (5TT) segmentation of the T1-weighted image (cortical and subcortical gray matter, white matter, CSF, and pathological tissue; Smith et al., 2012). In the same line, we produced bidirectional ROI to ROI tractograms for each participant planting a seed point 25.000 times in each voxel of the seeding ROI (MGN) with the following parameters: cutoff 0.1, maximum fiber length 50 mm, minimum fiber length 5 mm, FOD amplitude threshold of 0.1, and angle threshold of 30 degrees. The auditory thalamocortical MGN-PAC pathway was additionally reconstructed as an anatomical control using the same MGN ROI employed for the MGN-BLA reconstruction and the PAC ROI (see Table 1). A seed point was planted 25.000 times in each voxel of the seeding ROI (MGN) with the following parameters: FOD amplitude threshold of 0.1, maximum fiber length 50 mm, minimum fiber length 5 mm, and angle threshold of 30 degrees. Resulting MGN-BLA and MGN-PAC tractograms were constrained using inclusion and exclusion ROIs (see Table 1), ensuring biologically plausible reconstructions of the pathways. To quantify structural connectivity, both MGN-BLA and MGN-PAC targeted tractograms were combined with the whole brain tractogram using tckedit, and the SIFT2 algorithm was subsequently applied to the combined tractogram. SIFT2 assigns a quantitative weight to each streamline to achieve consistency between the reconstructed streamlines and the underlying fiber density (Smith et al., 2015). The resulting streamline weights were scaled by the global scaling factor μ, and Fiber Bundle Capacity (FBC) was calculated as the sum of the μ-scaled streamline weights, providing a quantitative estimate of the structural connectivity strength of the reconstructed pathways (Smith et al., 2022).

#### fMRI processing

##### fMRI preprocessing

Preprocessing of fMRI data was carried out using SPM12 (Welcome Department of Imaging Neuroscience, University College, London, UK; http://www.fl.ion.ucl.ac.uk/spm) on MATLAB R2019a (The Mathworks, Inc.). The participants’ volumes were slice-time corrected to the first data point and spatially realigned to the mean volume. Motion parameters were used as predictors of no interest in the model to account for translation and rotation along the three dimensions as determined during the realignment procedure. Anatomical T1-weighted images were coregistered to the mean functional image by applying a normalized mutual information three-dimensional rigid-body transformation and segmented into six tissue types (grey matter, white matter, CSF, soft tissue, skull, none of the above). Spatial transformation parameters derived from the segmentation and spatial normalization of the anatomical T1-weighted images to the Montreal Neurological Institute (MNI) space were then applied to the realigned EPIs and re-sampled in 2 × 2 × 2 mm^3^ voxels. Lastly, a 6-mm full-width half-maximum isotropic Gaussian kernel (FWHM) spatial smoothing was applied to all functional T2*-weighted volumes.

##### Amygdala ROI generation for fMRI analysis

Subject-specific anatomical ROIs were transformed from native T1 space to MNI152 standard space using the standard FreeSurfer/FSL registration pipeline and visually inspected to confirm accurate alignment. To generate study-specific ROIs for the fMRI analysis, the individual left and right whole amygdala masks in MNI152 space were thresholded at 0.5 and binarized, concatenated into 4D volumes using FSL, and voxel-wise probability maps were generated by averaging the binary masks across participants. Bilateral binary group ROIs were then obtained by retaining voxels present in at least 70% of participants. The resulting study-specific left and right whole amygdala masks were used for the small-volume correction (SVC) analysis described below.

##### fMRI statistical analysis

Data were analyzed using a random-effects model (Friston et al., 1999), implemented in a two-level procedure. For each participant, a general linear model (GLM) was specified with four condition regressors (Environmental-aversive, Environmental-neutral, Voice-aversive, and Voice-neutral), each convolved with the canonical hemodynamic response function (HRF). Six motion parameters obtained during the realignment procedure were included as nuisance regressors to account for variance associated with head motion. Parameter estimates were calculated for each condition, and the resulting effects were subsequently assessed at the group level using flexible factorial designs.

In the second level group analysis, a group-based statistical analysis was performed. The t-contrast images obtained in the first-level model were entered into two separate flexible factorial designs with sphericity correction for repeated measures (Friston et al., 2002) at whole-brain level. In the first flexible factorial design, factors included the Category of the sound (environmental or voice) and the Emotion (aversive or neutral), with no additional covariates of interest. Whole-brain analysis examined responses to each sound Category relative to baseline (Environmental Sounds > Baseline; Human Vocalizations > Baseline), the effects of Emotion within each category (aversive > neutral), and differences between sound categories (Environmental Sounds > Human Vocalizations and Human Vocalizations > Environmental Sounds), both across emotional conditions and separately for aversive and neutral sounds. Statistical inference was performed using family-wise error (FWE) correction for multiple comparisons. The second flexible factorial model was identical to the first in terms of factors but additionally included the Fiber Bundle Capacity (FBC) values of the left and right MGN-BLA tract, previously extracted from each participant (see above) as two continuous covariates. The model was used to examine whether individual differences in MGN-BLA structural connectivity were associated with neural responses as a function of Category and Emotion. To assess whether individual differences in structural connectivity were associated with emotion-related neural responses, we modelled interaction terms between each FBC measure and Emotion (FBC × Emotion; aversive versus neutral), separately for environmental sounds and human vocalizations. The corresponding contrasts were tested in both directions (neutral > aversive and aversive > neutral). Given our a priori hypothesis regarding emotion processing, analysis focused on amygdala responses. Small-volume correction (SVC) was applied using the group-average amygdala mask reconstructed from our sample. Peak-level significance was assessed using family-wise error (FWE) correction for multiple comparisons, with a threshold of p < 0.05 FWE- SVC. As an anatomical control, we additionally tested whether FBC of the MGN-PAC thalamocortical pathway was associated with amygdala responses to emotional sounds. Specifically, we modelled interaction terms between left and right MGN-PAC FBC measures and Emotion (FBC x Emotion; aversive versus neutral), and tested the corresponding contrasts in both directions (neutral > aversive and aversive > neutral), using the same amygdala SVC procedure and significance threshold. Finally, we modelled interaction terms between left and right MGN-BLA FBC measures and stimulus Category (Environmental Sounds versus Human Vocalizations), separately for aversive and neutral conditions. For each condition, we tested both contrast directions: FBC × (Environmental Sounds > Voices) and FBC × (Voices > Environmental Sounds), yielding the contrasts FBC × (environmental-aversive > voice-aversive), FBC × (voice-aversive > environmental-aversive), FBC × (environmental-neutral > voice-neutral), and FBC × (voice-neutral > environmental-neutral).

### Behavioral analysis

Behavioral ratings were analyzed to assess whether the stimuli differed in their perceived arousal and valence as a function of stimulus Category (environmental sounds versus human vocalizations) and pre-defined Emotion content (aversive versus neutral). To this end, separate linear mixed-effects models were fitted for arousal and valence ratings using the lme4 package (Bates et al., 2015) in R. Each model included stimulus Category (environmental sounds versus human vocalizations), Emotion (aversive versus neutral), and their interaction as fixed effects, while controlling for participant sex, given previously reported sex differences in affective processing and amygdala response (Im et al., 2018). Random intercepts were specified for both participants and sounds to account for repeated observations across subjects and stimuli. The significance of fixed effects was evaluated using analysis of variance (ANOVA). When significant interactions were observed, follow-up analyses were conducted using estimated marginal means with Bonferroni-adjusted pairwise comparisons implemented in the emmeans package (Lenth & Piaskowski, 2026), to examine aversive-neutral differences separately for environmental sounds and human vocalizations.

### Acoustic analysis

Acoustic analysis was performed in MATLAB using the NSL auditory processing toolbox (Neural Systems Laboratory, 2003). For each stimulus, a conventional spectrogram was computed using a short-time Fourier transform. Auditory spectrograms were then generated using the NSL cochlear model and transformed into spectrotemporal receptive field (STRF) representations using the NSL cortical model (Shamma, 2003). We focused on auditory spectral centroid as a measure of spectral energy distribution across environmental sounds and human vocalizations. This measure was selected based on previous evidence linking high spectral frequencies with perceived unpleasantness and amygdala response, for environmental scraping sounds (Kumar et al., 2008, 2012). Auditory centroid was calculated as the power-weighted mean frequency of the auditory spectrogram, providing a measure of the overall distribution of spectral energy. Thus, higher auditory centroid values reflect greater relative contribution of high-frequency spectral energy. For visualization purposes, STRFs were averaged separately for Environmental-aversive, Environmental-neutral, Voice-aversive, and Voice-neutral sounds (see Figure 4). Additionally, acoustic roughness was also assessed, given its previously reported relevance to human fearful vocalizations (screams; Arnal et al., 2015). Acoustic roughness was extracted using the modulationSpectrum() function implemented in the R package soundgen (Anikin, 2018). For each stimulus, the amplitude modulation (AM) spectrum was computed from the audio waveform (sampling rate = 44.1 kHz) using a 20 ms Hanning window with spectral normalization enabled. The modulation spectrum was estimated over modulation frequencies between 10 and 200 Hz, and roughness was quantified as the proportion of modulation spectrum (modulation frequency) within the range of 30-150 Hz, corresponding to rapid temporal amplitude fluctuations known to contribute to the percept of auditory roughness. The resulting auditory centroid and roughness values were used in subsequent statistical analyses.

### Acoustic, neural, and behavioral associations

#### Acoustic properties of the stimuli

Initially, to characterize acoustic differences between stimuli, separate linear models were fitted with either auditory spectral centroid or acoustic roughness as the dependent variable. Each model included Category (environmental sounds versus human voices), Emotion (aversive, neutral), and their interaction as predictors. Main and interaction effects were evaluated using analysis of variance (ANOVA). When significant effects were observed, pairwise comparisons among all Category × Emotion condition combinations were conducted using estimated marginal means (emmeans package) with Bonferroni correction for multiple comparisons.

#### Associations between acoustic properties and subjective emotional ratings

To examine the relationship between acoustic properties and subjective emotional ratings, separate linear mixed-effects models were fitted for arousal and valence ratings. Models included either auditory spectral centroid or acoustic roughness, stimulus Category (environmental sounds versus human vocalizations), and their interaction as fixed effects, while controlling for participant sex. Continuous predictors were standardized, and random intercepts for participant and stimulus were included to account for non-independence of observations. When significant acoustic feature (either centroid or roughness) × Category interactions were observed, follow-up simple slopes analyses were conducted using estimated marginal trends (emmeans package) to examine the association between the acoustic feature and ratings within each category, and to test whether slopes differed significantly between categories. Emotion was not included in these models, as the objective of this analysis was to characterize the relationship between acoustic properties and subjective ratings across emotional conditions, and to examine whether this relationship differed between environmental sounds and human vocalizations.

#### Individual differences in acoustic-affective associations and MGN-BLA structural connectivity

Finally, we investigated whether individual differences in MGN-BLA structural connectivity were related to the association between acoustic properties and subjective emotional ratings. This analysis was motivated by the possibility that the functional relevance of the auditory thalamo-amygdala pathway relates to the affective significance of acoustic features previously linked to emotion and salience perception (e.g., spectral centroid and roughness; Arnal et al., 2015; Kumar et al., 2012). First, we examined, at the individual level, how strongly each participant’s ratings were related to the acoustic properties of the sounds. For each participant, we estimated the relationship between the relevant acoustic feature (auditory spectral centroid for environmental sounds and acoustic roughness for human vocalizations; Arnal et al., 2015; Kumar et al., 2012) and subjective ratings separately for aversive and neutral sounds. Given the limited number of stimuli within each emotional condition, we assessed these associations using weighted least-squares regression (Montgomery et al., 2021), with stimulus weights determined by their normalized distance from the inner boundary of the corresponding category-specific acoustic range. This approach was intended to reduce the contribution of stimuli located at the inner acoustic boundaries (after inspection of their acoustic values) when estimating category-specific slopes, while retaining all observations. Specifically, the weighting function was calibrated to confine downweighing to a narrow region near the inner acoustic boundaries, with weights increasing exponentially from 0.05 at the boundary toward 1 and recovering 95% of their total increase within 5% of the acoustic range of each emotional condition. Comparable results were obtained using alternative transition widths (2-10%), indicating that the findings were not critically dependent on the selected weighting parameter. The same weighting procedure was applied to all stimulus categories and acoustic features. The resulting slopes quantified the direction and magnitude of the relationship between the acoustic feature and subjective ratings for each participant. Slope-difference scores (aversive minus neutral) were subsequently calculated and entered into participant-level regression analyses.

We then tested whether these individual slope differences were associated with MGN-BLA structural connectivity using multiple linear regression models, with arousal- or valence-related slope differences as dependent variables and MGN-BLA FBC as the main predictor. Left and right MGN-BLA FBC were examined in separate models, controlling for participant sex. For environmental sounds, analyses involving left MGN-BLA FBC additionally controlled for left amygdala responses to aversive relative to neutral sounds (beta estimates extracted from the anatomically defined whole-amygdala mask), given the previously observed association between the tract and amygdala response. Continuous predictors were standardized prior to analysis. Sensitivity analyses included models without covariates and leave-one-participant-out (LOO) analyses. Finally, for significant associations, we performed additional analyses using the thalamocortical MGN-PAC as an anatomical control, testing whether MGN-PAC FBC was associated with the corresponding individual slope differences and whether the associations with MGN-BLA FBC persisted after additionally adjusting for FBC of this control tract. We also formally compared the standardized regression coefficients of MGN-BLA and MGN-PAC FBC within the same model, controlling for participant sex and amygdala responses. For our significant centroid-arousal association, we additionally tested whether the relationship with MGN-BLA FBC persisted after controlling for individual differences in centroid-valence slope differences.

## Results

Our aim was to investigate whether the human auditory thalamo-amygdala pathway is involved in the affective processing of naturalistic sounds and whether its structural connectivity relates to the affective significance of their acoustic properties. To this end, we first reconstructed the MGN-BLA pathway in participants using diffusion-weighted imaging and confirmed the emotional impact of the stimuli through subjective arousal and valence ratings. We then examined whether individual differences in MGN-BLA structural connectivity were associated with differential amygdala responses across emotional conditions for environmental sounds and human vocalizations. Finally, we characterized the acoustic properties of the stimuli, focusing on auditory spectral centroid and roughness, examined their associations with subjective emotional ratings, and tested whether these acoustic-affective relationships varied with individual MGN-BLA structural connectivity.

### Reconstruction of the subcortical MGN-BLA pathway

We reconstructed a white matter tract connecting the thalamic MGN to the BLA (Figure 1), corresponding to our previously characterized auditory subcortical pathway for fear processing in humans (Cinca-Tomás et al., 2026; Kosteletou-Kassotaki et al., 2026a). MGN-BLA connections were successfully reconstructed in the majority of participants (88.6% and 97.1% in the left and right hemispheres, respectively). The mean number of reconstructed streamlines was 234.39 ± 512.03 in the left and 830.89 ± 1914.88 in the right hemisphere. Despite the numerically higher streamline count in the right hemisphere, this difference did not reach statistical significance (p = 0.082). The reconstructed pathway from a representative subject is shown in Figure 1.

**Figure 1:**
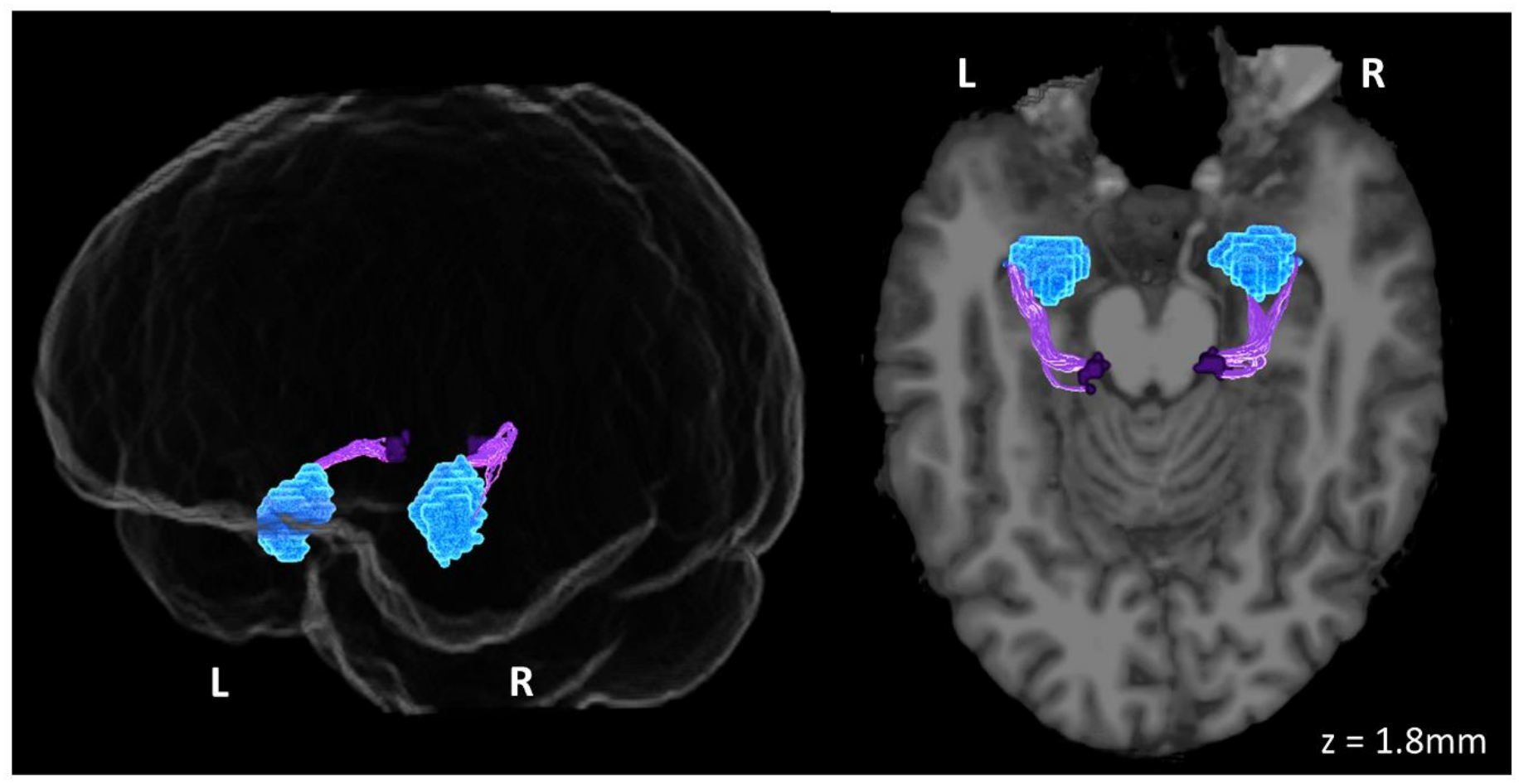
Probabilistic tractography reconstruction of the MGN-BLA tract, in a representative subject. Fibers (depicted as purple streamlines) reconstructed seeding from the medial geniculate nucleus (MGN; purple) and terminating to the basolateral amygdala (BLA; light blue). (Left) 3D representation of the reconstructed pathway in a glass brain. (Right) MGN-BLA tract in an axial slice (z = 1.8 mm).

### Aversive sounds elicited higher arousal and more negative valence ratings than neutral sounds

To verify the emotional manipulation, arousal and valence ratings were analyzed as a function of stimulus Category (Environmental versus Voice) and Emotion (Aversive versus Neutral). A linear mixed-effects model for arousal ratings revealed significant main effects of Category (F (1, 26) = 8.00, p = 0.009, ηp² = 0.235), and Emotion (F (1, 26) = 138.04, p < 0.001, ηp² = 0.842), as well as a significant Category × Emotion interaction (F (1, 26) = 7.85, p = 0.009, ηp² = 0.232). Follow-up comparisons showed that aversive sounds were rated as more arousing than neutral sounds for both environmental (t _(26)_ = 7.07, p < 0.001), and voice (t _(26)_ = 9.39, p < 0.001) categories. Importantly, the aversive-neutral difference was larger for voices (ΔM = 1.66) than for environmental sounds (ΔM = 1.02), indicating a stronger effect of emotion on arousal ratings for voices.

A similar analysis of valence ratings revealed significant main effects of Category (F (1, 26) = 18.30, p = 0.0002, ηp² = 0.41), and Emotion (F (1, 26) = 176.23, p < 0.001, ηp² = 0.87). The Category × Emotion interaction did not reach significance (F (1, 26) = 3.68, p = 0.066). Follow-up comparisons confirmed significant differences between aversive and neutral sounds within both environmental (t _(26)_ = 12.01, p < 0.001) and voice (t _(26)_ = 7.33, p < 0.001) categories. Thus, aversive sounds were rated as more negative than neutral sounds regardless of stimulus category. Note that higher valence scores corresponded to more negative emotional ratings (Figure 2). The relationship between subjective emotional ratings and the acoustic properties of the stimuli, particularly auditory spectral centroid and roughness, is examined in the final section of the Results.

**Figure 2:**
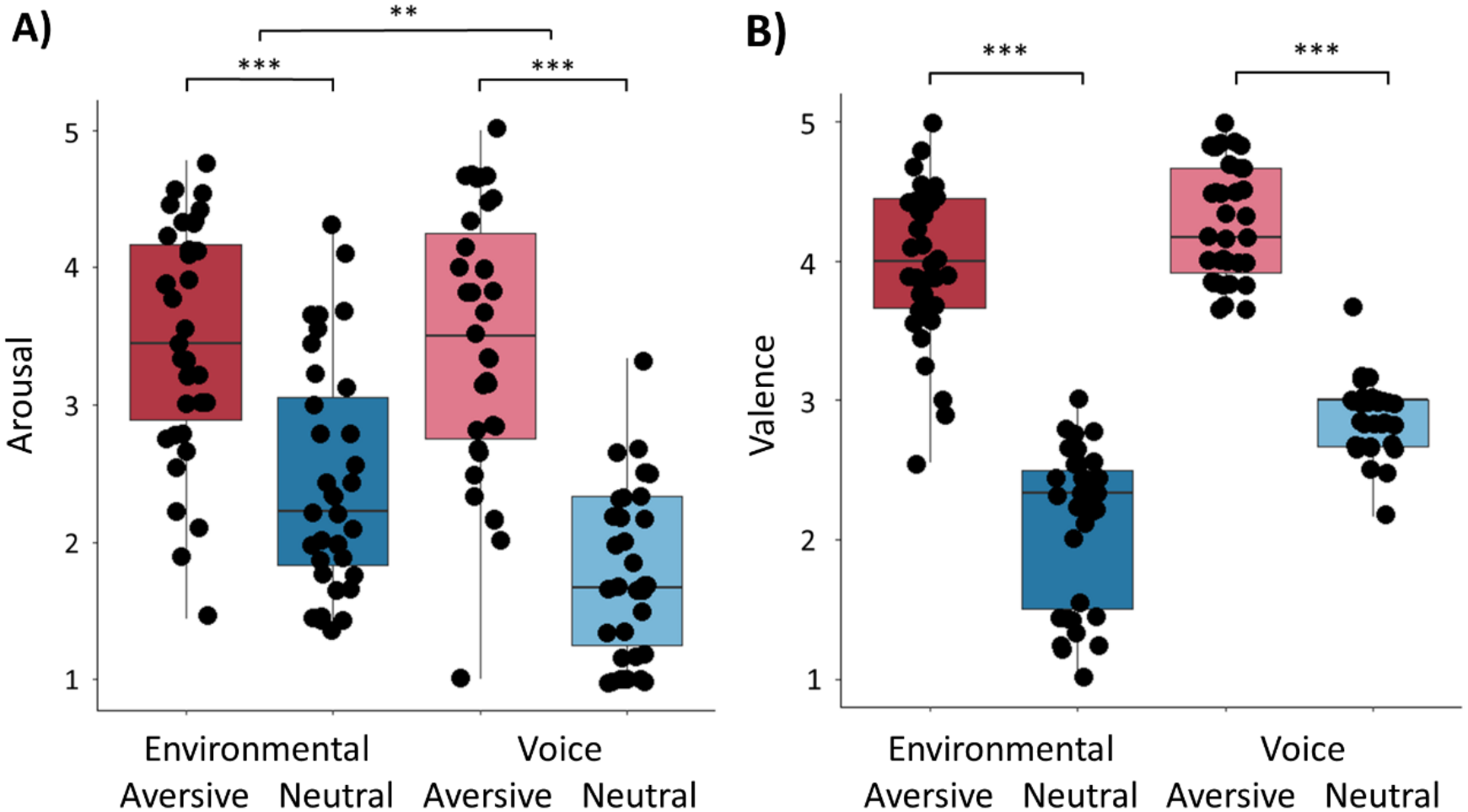
Subjective arousal and valence ratings across sound categories and emotional conditions. Boxplots show subjective (A) arousal and (B) valence ratings for environmental sounds and human vocalizations in aversive and neutral conditions. Across both sound categories, aversive stimuli were rated as more arousing and more negative than neutral stimuli. The aversive-neutral difference in arousal was greater for human vocalizations than for environmental sounds, whereas the corresponding difference in valence did not significantly differ between categories. Points represent individual observations, boxes indicate the interquartile range (IQR), and center lines represent the median. *** p < 0.001, ** p < 0.01.

### Brain responses to the sounds

Whole-brain analysis conducted without structural connectivity covariates revealed significant responses to both environmental sounds and human voices relative to baseline, involving bilateral auditory cortical regions for both categories and additional amygdala responses for human vocalizations (see Supplementary Figure S1, Table S1). Comparisons between sound categories revealed greater responses to voices than environmental sounds in bilateral auditory cortices, with no significant differences for the reverse contrast at the corrected threshold. Regarding emotional content, aversive relative to neutral environmental sounds elicited greater responses in bilateral auditory cortices, whereas no significant differences were observed for the Voice-aversive > Voice-neutral contrast. No significant emotion-related responses were detected in the amygdala for the aversive > neutral contrast in either sound category, even at an uncorrected threshold of p < 0.001 (Supplementary Figure S1, Table S1). For completeness, we additionally examined differences between environmental sounds and human vocalizations separately for aversive and neutral conditions. Human vocalizations elicited greater responses than environmental sounds in bilateral auditory cortices for both the Voice-aversive > Environmental-aversive and Voice-neutral > Environmental-neutral contrasts. No significant differences were observed for the reverse contrasts (Environmental-aversive > Voice-aversive and Environmental-neutral > Voice-neutral; Table S1).

### Structural connectivity of the MGN-BLA pathway was associated with amygdala responses to neutral versus aversive environmental sounds

To investigate whether individual differences in MGN-BLA structural connectivity were associated with emotion-related responses to the sounds, left and right fiber bundle capacity (FBC) of the MGN-BLA pathway were entered as covariates of interest in the second-level general linear model. Statistical inference was restricted to a priori regions of interest using small-volume correction (SVC) within independently defined anatomical masks of the bilateral amygdala. For the Environmental-neutral > Environmental-aversive contrast, greater left MGN-BLA FBC was significantly associated with enhanced differential responses in the left amygdala (MNI: −26, −10, −20; T = 4.14, p = 0.003, 66 voxels, peak-level FWE-corrected within the amygdala ROI; Figure 3A). Contrast estimates extracted from the peak voxel indicated positive associations to Environmental-neutral associations and negative responses to Environmental-aversive sounds among individuals with greater left MGN-BLA FBC (Figure 3B; see Supplementary Material and Figure S2 for additional details). These findings suggest that individual differences in MGN-BLA structural connectivity are associated with differential amygdala responses to environmental sounds as a function of their affective significance. No similar associations were observed for the Environmental-aversive > Environmental-neutral, Voice-aversive > Voice-neutral, or Voice-neutral > Voice-aversive contrasts. As an anatomical control, we additionally examined whether FBC of the auditory thalamocortical MGN-PAC pathway was associated with amygdala responses to neutral relative to aversive environmental sounds and vice versa. No significant associations between MGN-PAC FBC and amygdala responses were observed in either hemisphere for the Environmental-neutral > Environmental-aversive or Environmental-aversive > Environmental-neutral contrasts after small-volume correction (SVC; peak-level FWE-corrected within the amygdala ROI, p > 0.05).

**Figure 3:**
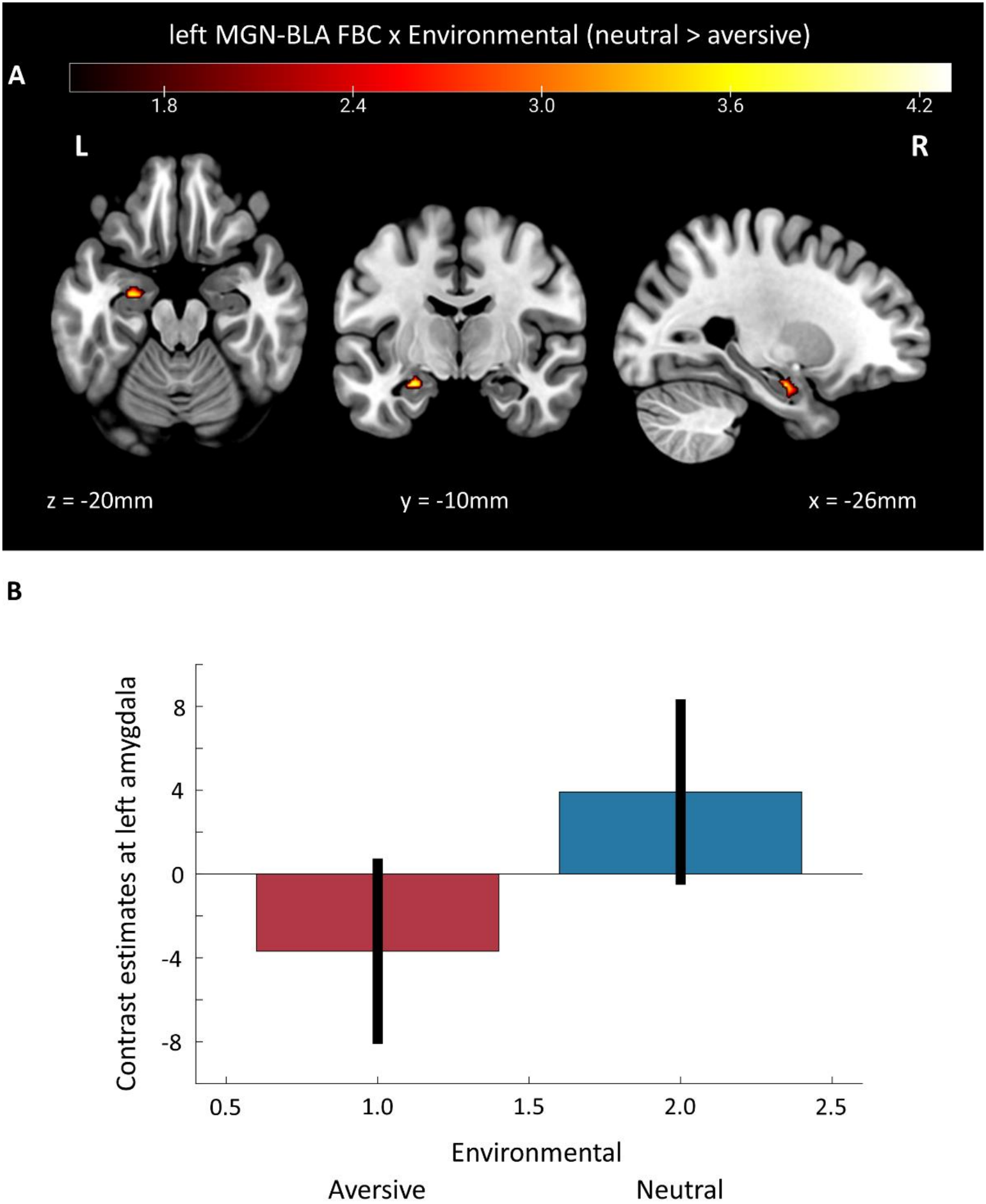
Association between MGN-BLA structural connectivity and amygdala responses to neutral versus aversive environmental sounds. (A) Greater left MGN-BLA fiber bundle capacity (FBC) was associated with stronger left amygdala response (MNI: −26, −10, −20) to neutral relative to aversive environmental sounds (Environmental-neutral > Environmental-aversive). Statistical significance was determined using peak-level family-wise error correction (p < 0.05, FWE-corrected) within a study-specific left amygdala mask derived from participants’ anatomical segmentations (small-volume correction, SVC). Statistical maps are displayed on the MNI template at p < 0.05 uncorrected, for visualization purposes. Coordinates are reported in MNI space. (B) Contrast estimates extracted from the peak voxel of left amygdala, as a function of structural connectivity of left MGN-BLA, for the Environmental-aversive and Environmental-neutral conditions, illustrating the opposite response profiles underlying the Environmental-neutral > Environmental-aversive effect. Error bars represent standard deviations.

Regarding the interaction between left/right MGN-BLA FBC measures and stimulus category (Environmental Sounds versus Human Vocalizations), examined separately for aversive and neutral conditions, greater left MGN-BLA FBC was significantly associated with increased differential activation in the left amygdala for the Environmental-aversive > Voice-aversive contrast (MNI: −28, −2, −26; T = 3.20, p = 0.044, peak-level FWE-corrected within the amygdala ROI). No other interaction effects survived correction for multiple comparisons.

### Auditory spectral centroid and subjective emotional ratings

To investigate the relationship between acoustic properties, emotional ratings, and MGN-BLA structural connectivity, we focused on auditory spectral centroid and roughness, given previous evidence linking amygdala responses and emotional subjective perception with both parameters (Arnal et al., 2015; Kumar et al., 2008, 2012). Spectrotemporal representations of the stimuli are depicted in Figure 4. Auditory spectral centroid was defined as the power-weighted mean frequency after applying the cochlear model. A two-way ANOVA revealed significant main effects of Category (F (1, 26) = 87.10, p < 0.001, ηp² = 0.77), and Emotion (F (1, 26) = 124.56, p < 0.001, ηp² = 0.83), as well as a significant Category × Emotion interaction (F (1, 26) = 67.90, p < 0.001, ηp² = 0.72). Post hoc Bonferroni-corrected comparisons showed that aversive environmental sounds exhibited higher auditory centroids (M = 7618.03 Hz, 95% CI [6846, 8390]) than neutral environmental sounds (M = 1982.42 Hz, 95% CI [1211, 2754], p < 0.001). No significant difference was observed between aversive vocalizations (M = 1968 Hz, 95% CI [1022, 2913]), and neutral vocalizations (M = 1631 Hz, 95% CI [686, 2576], p = 1.00). At the same time, aversive environmental sounds showed higher centroids than aversive vocalizations (p < 0.001), and neutral vocalizations (p < 0.001). No other comparisons were significant (all ps = 1.00; see Figure 5A). This pattern indicates that auditory spectral centroid differentiated aversive from neutral environmental sounds, but not aversive from neutral human vocalizations.

**Figure 4:**
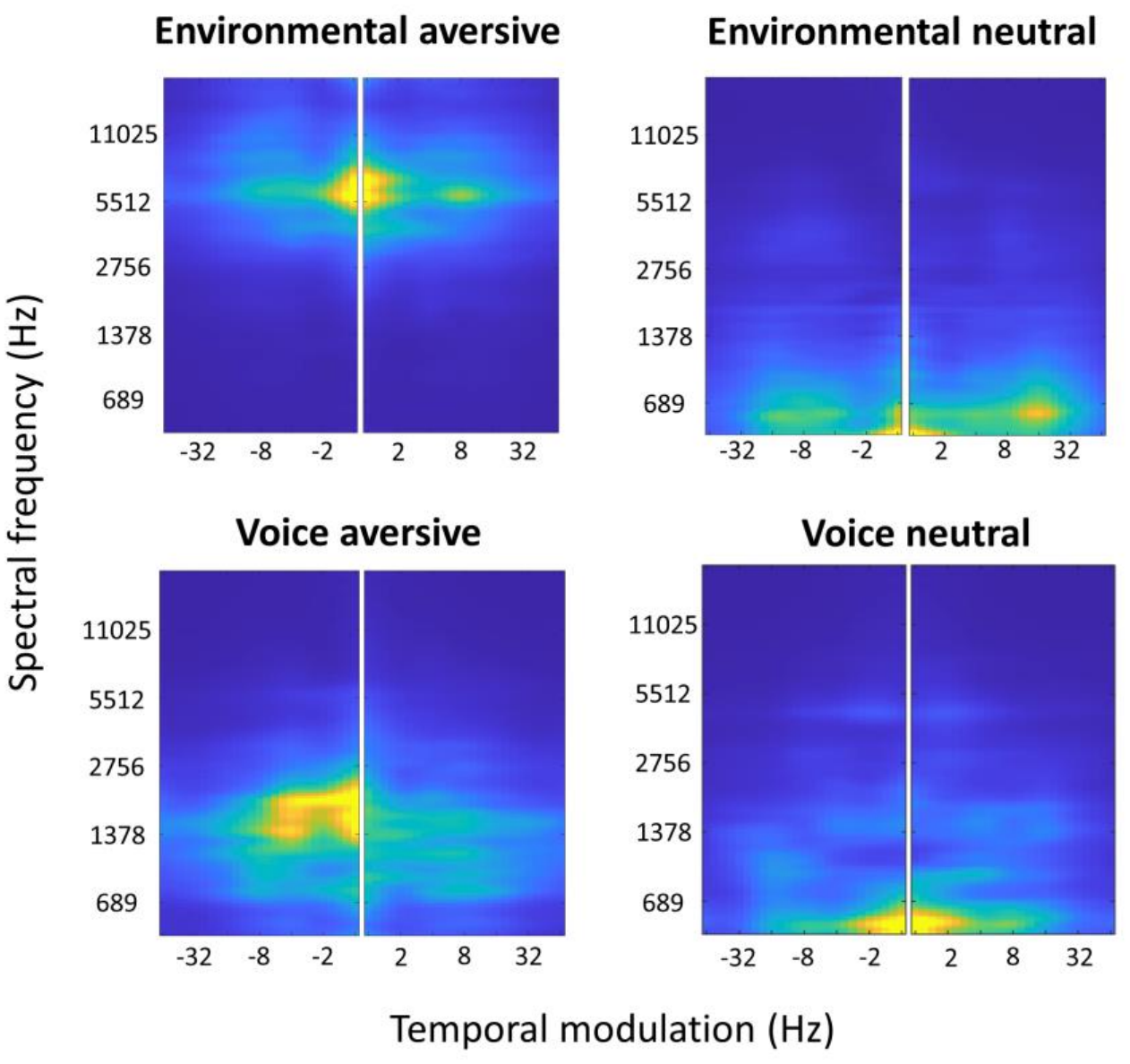
Average spectrotemporal representations of the auditory stimuli. Mean spectrotemporal representations are shown for aversive environmental (scraping) sounds (upper left), neutral environmental sounds (upper right), aversive vocalizations (lower left), and neutral vocalizations (lower right). Spectral frequency is plotted on the y-axis and temporal modulation frequency on the x-axis. Warmer colors indicate greater acoustic energy. Environmental aversive sounds exhibit greater energy at higher spectral frequencies compared to their neutral counterparts.

**Figure 5:**
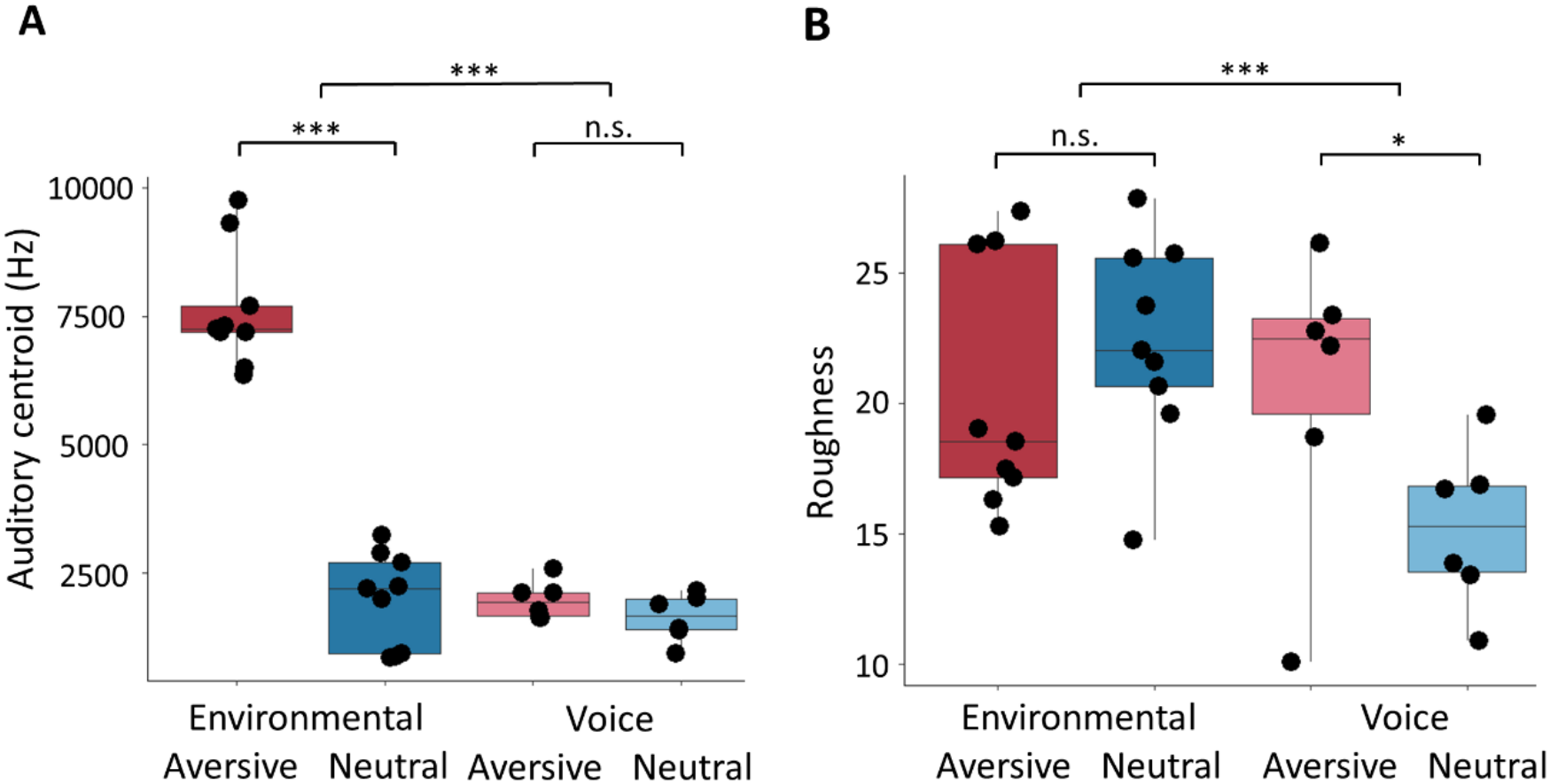
(A) Auditory centroid and (B) roughness of aversive and neutral environmental sounds and human vocalizations. Aversive environmental sounds exhibited higher auditory centroids than neutral environmental sounds and both aversive and neutral human vocalizations. In contrast, roughness was higher for aversive than neutral human vocalizations, whereas it did not differ between aversive and neutral environmental sounds. Points represent individual stimuli, boxes indicate the interquartile range (IQR), and center lines represent the median. (*** p < 0.001, Bonferroni-corrected).

We next examined whether auditory centroid was associated with subjective emotional ratings. Linear mixed-effects models revealed that higher auditory centroids were associated with greater arousal ratings (β = 0.47, SE = 0.13, t _(26)_ = 3.64, p = 0.0012) and more negative valence ratings (β = 0.81, SE = 0.13, t _(26)_ = 6.09, p < 0.001). For valence, a significant main effect of Category was also observed (p = 0.022), indicating that human vocalizations were rated as more negative than environmental sounds. Neither Sex (p = 0.215) nor the auditory centroid × Category interaction was significant for either arousal (p = 0.128) or valence (p = 0.498), suggesting that the relationship between auditory centroid and subjective emotional ratings was comparable across environmental sounds and human vocalizations (see Figure 6).

**Figure 6:**
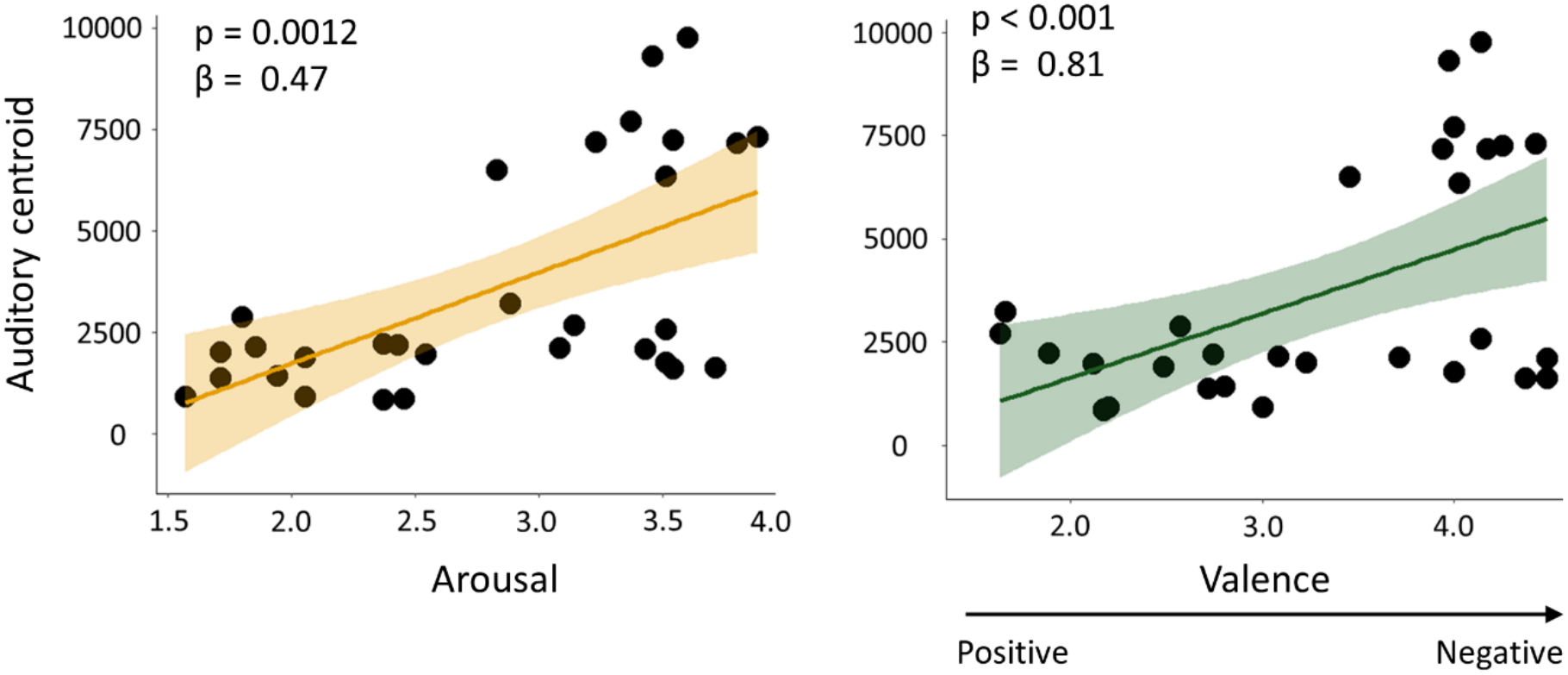
Association between auditory spectral centroid and emotional ratings for environmental sounds and human vocalizations. Positive associations of auditory spectral centroid with arousal (left) and valence ratings (right) across aversive and neutral environmental sounds and voices. Sounds with greater relative energy at higher spectral frequencies (as reflected by auditory spectral centroid) were perceived as more arousing and negative. Regression lines and 95% confidence intervals are shown.

### Acoustic roughness and subjective emotional ratings

In turn, we evaluated acoustic roughness, which was extracted using the modulationSpectrum() function implemented in the R package soundgen (Anikin, 2018). A two-way ANOVA revealed a significant Category × Emotion interaction (F (1, 26) = 4.92, p = 0.036, ηp² = 0.16). Follow-up comparisons showed significantly higher roughness for aversive than neutral vocalizations (M = 20.54 vs. 15.20, p = 0.034), whereas no significant difference was observed between aversive and neutral environmental sounds (M = 20.39 vs. 22.39, p = 0.345; Figure 5B). These findings suggest that the acoustic properties distinguishing aversive from neutral sounds differed across stimulus categories, with higher auditory spectral centroid characterizing aversive environmental sounds and greater roughness characterizing fearful vocalizations.

We next examined whether acoustic roughness was associated with subjective emotional ratings. Following the same approach as for auditory centroid, we assessed the relationships between roughness and arousal and valence ratings using linear mixed-effects models. For arousal ratings, neither the main effect of roughness (F (1, 26) = 1.59, p = 0.219), the main effect of Category (F (1, 26) = 0.32, p = 0.579), nor the roughness × Category interaction reached significance (F (1, 26) = 3.20, p = 0.085), suggesting that roughness did not reliably contribute to perceived arousal in our data. In contrast, for valence ratings, a significant roughness × Category interaction was observed (F (1, 26) = 4.91, p = 0.036, ηp² = 0.16), indicating that the association between roughness and valence differed across sound categories. Follow-up analyses revealed opposite trends across categories, with roughness showing a negative association with valence ratings for environmental sounds (β = -0.33, p = 0.173) and a positive association for human vocalizations (β = 0.43, p = 0.096), although neither association was individually significant. Neither the main effect of roughness (F (1, 26) = 0.08, p = 0.779), Category (F (1, 26) = 3.02, p = 0.094), nor the effect of Sex (F (1, 33) = 1.60, p = 0.215) was significant. This pattern suggests that the affective significance of acoustic roughness may depend on the nature of the sound.

### MGN-BLA structural connectivity was associated with the affective significance of spectral properties of environmental sounds

Finally, we investigated whether individual differences in MGN-BLA structural connectivity were associated with the relationship between acoustic properties and subjective emotional ratings. Based on the preceding findings, we examined auditory spectral centroid for environmental sounds and acoustic roughness for human vocalizations, considering their relationships with both arousal and valence. For each participant, we estimated weighted acoustic-affective slopes separately for aversive and neutral sounds and calculated their difference (aversive minus neutral; see Methods). For environmental sounds, we examined whether MGN-BLA structural connectivity was associated with individual differences in centroid-arousal slope differences. A linear regression model controlling for amygdala responses to aversive relative to neutral sounds and sex revealed a positive association between left MGN-BLA structural connectivity and the difference in centroid-arousal slopes (β = 0.546, SE = 0.17, t _(31)_ =3.210, p = 0.003; Figure 7A). No significant association was observed for right MGN-BLA connectivity (β = -0.107, p = 0.557).

**Figure 7:**
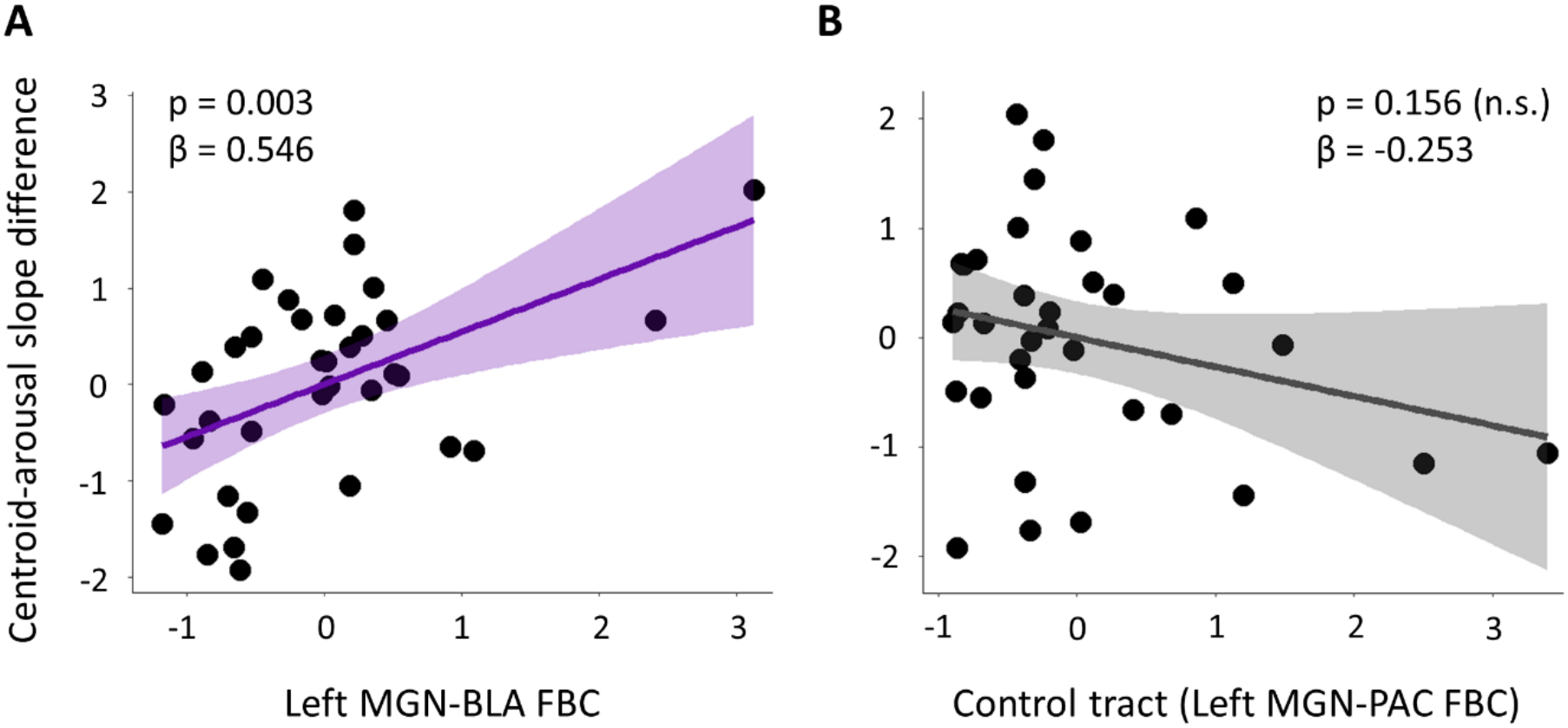
Association between thalamo-amygdala and (control) thalamocortical structural connectivity and centroid-arousal relationships for environmental sounds. (A) Greater left MGN-BLA fiber bundle capacity (FBC) was associated with a larger difference in centroid-arousal weighted slopes between aversive and neutral environmental sounds (Aversive - Neutral) (p < 0.05 in 34/35 leave-one-participant-out iterations). (B) Left MGN-PAC fiber bundle capacity was not associated with difference in centroid-arousal weighted slopes between aversive and neutral environmental sounds (Aversive - Neutral). Positive values indicate a stronger relationship between auditory spectral centroid and perceived arousal for aversive than for neutral environmental sounds. The regression line and 95% confidence intervals are depicted.

Excluding amygdala responses and sex from the model did not impact the statistical significance of the association (β = 0.437, p = 0.009). Furthermore, we performed sensitivity analysis to assess its robustness. Specifically, a leave-one-out analysis was conducted by re-estimating the same regression model after excluding each participant in turn. The association remained positive across all 35 iterations and statistically significant in 34 out of them (p < 0.05), with the remaining iteration yielding a p-value of 0.052. The regression coefficients remained relatively stable across iterations (β range = 0.466-0.626), indicating that the observed positive association was not driven by the inclusion of any single participant.

Furthermore, to assess whether the centroid-arousal association was also observed for the auditory thalamocortical control pathway, we examined the relationship between left MGN-PAC FBC and individual differences in centroid-arousal slopes. This association was not significant (β = -0.214, p = 0.218), nor was it significant after controlling for sex and amygdala responses (β = - 0.281, p = 0.128; Figure 7B). Moreover, the association between left MGN-BLA FBC and centroid-arousal slope differences remained significant when MGN-PAC FBC was included as an additional control covariate (β = 0.527, p = 0.004). A formal comparison of the two pathways revealed a significant difference between their associations with individual centroid-arousal slope differences, even after controlling for sex and amygdala responses (t _(30)_ = 3.317, p = 0.002). Whereas MGN-BLA connectivity showed a positive association, MGN-PAC connectivity showed a non-significant negative association. These findings support the anatomical selectivity of the observed association for the subcortical MGN-BLA pathway, relative to the thalamocortical control pathway.

Interestingly, amygdala responses were not associated with individual differences in centroid-arousal slopes when included as a covariate in the model examining left MGN-BLA structural connectivity (β = 0.228, p = 0.191). Likewise, amygdala responses alone did not predict individual differences in centroid-arousal slopes (β = -0.009, p = 0.959). Thus, this association persisted after controlling for differential amygdala responses to aversive versus neutral environmental sounds.

Conversely, and following the same logic but with valence ratings, a linear regression model controlling for amygdala responses to aversive relative to neutral sounds and sex revealed no association between left MGN-BLA structural connectivity and the difference in centroid-valence slopes (β = -0.139, SE = 0.19, t _(31)_ = -0.737, p = 0.467). The association was also non-significant for right MGN-BLA connectivity (β = 0.103, p = 0.559). Similarly, no significant association was observed between the control MGN-PAC structural connectivity and individual differences in centroid-valence slope differences in either the left (β = 0.003, p = 0.989), or the right hemisphere (β = -0.319, p = 0.059), controlling for sex and amygdala responses. Together, these findings suggest that MGN-BLA structural connectivity may be associated with individual differences in the relationship between auditory spectral centroid and perceived arousal, whereas no significant association was observed for valence. Such association did not emerge for the control thalamocortical MGN-PAC pathway. Importantly, the association between left MGN-BLA structural connectivity and centroid-arousal slope differences remained significant after additionally controlling for individual differences in centroid-valence slopes (β = 0.441, p = 0.01), suggesting that the observed association with arousal was not accounted for by individual differences in centroid-valence relationships. Overall, this pattern raises the possibility that the functional relevance of the auditory thalamo-amygdala pathway relates to the affective significance of spectral properties of environmental sounds.

For human vocalizations, we next examined whether a similar association was observed for acoustic roughness. For each participant, we calculated the difference between roughness-arousal slopes for aversive and neutral vocalizations (Aversive - Neutral). Linear models controlling for sex revealed no significant associations with MGN-BLA structural connectivity in either the left (β = -0.106, p = 0.550) or right hemisphere (β = 0.110, p = 0.539). Similarly, for valence ratings, no significant associations with MGN-BLA structural connectivity were observed in either the left (β = -0.247, p = 0.150) or right hemisphere (β = -0.089, p = 0.610). Overall, these findings suggest that MGN-BLA structural connectivity may be associated with individual differences in how auditory spectral centroid relates to perceived arousal in aversive versus neutral environmental sounds, whereas no comparable association was observed for acoustic roughness in human vocalizations.

## Discussion

Here, we provide converging evidence for the involvement of the human auditory thalamo-amygdala pathway in the affective processing of naturalistic sounds and the affective significance of their acoustic properties. Combining diffusion-weighted imaging, functional MRI, acoustic analyses, and behavioral ratings, and building on our previous findings linking this pathway to auditory and fear processing (Cinca-Tomás et al., 2026; Kosteletou-Kassotaki et al., 2026a), we show that individual differences in MGN-BLA structural connectivity are associated with differential amygdala responses to neutral and aversive environmental sounds. Importantly, greater connectivity in this pathway was associated with a stronger relationship between auditory spectral centroid and perceived arousal for aversive versus neutral environmental sounds. These findings provide new insights into the functional relevance of the human auditory ‘low road’, suggesting that its contribution to affective sound processing may be partly related to specific acoustic properties of potential evolutionary relevance.

The auditory thalamo-amygdala pathway has long been implicated in fear conditioning and affective function in non-human animals (LeDoux et al., 1984; Phelps & LeDoux, 2005; Shinonaga et al., 1994), while its anatomical organization and functional relevance in humans have only recently begun to emerge (Cinca-Tomás et al., 2026; Kosteletou-Kassotaki et al., 2026a, 2026b). Our previous studies identified an auditory subcortical pathway associated with individual fearfulness and auditory function, and subsequently linked its structural connectivity to amygdala responses to rapidly modulated sounds during fear conditioning. The present findings extend this evidence to naturalistic environmental sounds, beyond experimentally conditioned threat. Structural connectivity of the MGN-BLA pathway was associated with amygdala responses to neutral versus aversive environmental sounds. Although the direction of this association was unexpected based on our previous findings (Cinca-Tomás et al., 2026), the results suggest a role of the tract in affective discrimination of the stimuli, and are consistent with a proposed role of the BLA as a ‘switchboard’ in affective processing (Terburg et al., 2012). In turn, individual differences in MGN-BLA connectivity were associated with the extent to which auditory centroid was related to perceived emotional arousal for aversive versus neutral environmental sounds. This raises the possibility that this pathway contributes to linking acoustic information with subjective emotional experience. This interpretation is consistent with proposals that the MGN-amygdala pathway supports the evaluation of biologically relevant auditory information by providing a potential route for salient acoustic cues to reach the amygdala (Bordi & LeDoux, 1994; LeDoux et al., 1984). Moreover, the absence of comparable associations for the control thalamocortical MGN-PAC pathway in our analyses further supports the functional relevance of the thalamo-amygdala connection, rather than auditory thalamic connectivity in general, to affective sound evaluation. Nevertheless, the contribution of MGN-BLA may occur in parallel with other thalamo-amygdala pathways or indirect routes through auditory cortical regions (Domínguez-Borràs et al., 2025). The relative contributions of these pathways remain to be determined.

Notably, individual differences in centroid-arousal slopes were not associated with differential amygdala responses, although this should be interpreted cautiously. Our task was not designed to parametrically manipulate auditory centroid, which may have reduced sensitivity to detect direct relationships between amygdala activity and behavioral discrimination of spectral cues. Indeed, previous work has reported associations between acoustic spectral properties and amygdala responses to aversive sounds (Kumar et al., 2012), suggesting that the amygdala can be sensitive to such features under appropriate experimental conditions. Nevertheless, the association between left MGN-BLA structural connectivity and centroid-arousal slope differences persisted after accounting for amygdala responses. Future studies employing parametric manipulations of acoustic features will be needed to clarify how auditory feature encoding within the amygdala relates to behaviorally relevant affective judgments.

Interestingly, although auditory centroid was strongly associated with both perceived arousal and valence, a significant relationship with MGN-BLA connectivity emerged only for the centroid-arousal association. This relationship remained significant after accounting for centroid-valence association in participants, suggesting that it cannot be readily explained by the overlap between both emotional dimensions. One possible interpretation is that this pathway may be particularly relevant to how acoustic information contributes to perceived emotional intensity. This would be consistent with a role of the human amygdala in processing stimulus salience and emotional intensity beyond valence alone (Davis & Whalen, 2001; Lewis et al., 2007; Phan et al., 2003; Phelps & LeDoux, 2005). However, a direct link with amygdala function remains to be established. Remarkably, animal evidence provides a neurobiological context for the relationship between MGN-BLA connectivity and spectral-affective processing. Electrophysiological recordings in rats have shown that neurons in auditory thalamic regions giving rise to projections to the amygdala tend to respond preferentially to higher-frequency tones (16-30 kHz; Bordi & LeDoux, 1994). These neurons exhibit response properties resembling those of lateral amygdala neurons (Bordi & LeDoux, 1994). Although sensitivity to pure-tone frequency may not be equated with the spectral properties of complex sounds, these observations are consistent with a potential contribution of this pathway to the processing of high-frequency spectral information. From an evolutionary perspective, the affective significance of certain acoustic properties may have been shaped to facilitate the detection of biologically salient signals (Kumar et al., 2008). Greater energy at high frequencies may confer an evolutionary advantage in detecting potentially threatening sounds, although its affective relevance may depend on the sound source and context. Together with our previous findings linking the human auditory thalamo-amygdala pathway to threat cues with rapid temporal modulations (Cinca-Tomás et al., 2026), the present results raise the possibility that the functional relevance of this pathway may relate to the affective significance of different spectrotemporal properties. It is worth noting that both environmental sounds and human vocalizations were perceived as more negative and arousing in their aversive conditions, with an even more pronounced aversive-neutral difference in arousal ratings for vocalizations. Despite these differences, no significant differential amygdala responses to aversive versus neutral sounds were observed for either category in the absence of structural connectivity covariates. This contrasts with previous evidence of enhanced amygdala responses to environmental scraping sounds, fearful voices and screams (Arnal et al., 2015; Domínguez-Borràs et al., 2019; Fecteau et al., 2007; Kumar et al., 2012). This dissociation between subjective ratings and amygdala responses may reflect limited sensitivity of our experimental paradigm or comparable amygdala engagement across emotional conditions. In turn, spectral centroid more clearly distinguished aversive from neutral environmental sounds, whereas roughness distinguished fearful from neutral vocalizations, consistent with their reported relevance in naturally unpleasant sounds and alarm signals, respectively (Arnal et al., 2015; Kumar et al., 2008, 2012). However, for human vocalizations, MGN-BLA connectivity was not associated with either differential amygdala responses or roughness-affective relationships. These findings do not necessarily contradict our previous evidence linking MGN-BLA connectivity to amygdala responses for rapidly amplitude-modulated voices during fear conditioning (Cinca-Tomás et al., 2026). First, acoustic roughness is a complex perceptual attribute that cannot be fully characterized by amplitude modulation rate alone. Second, our two studies differ in both the origin of the emotional significance of the stimuli (acquired versus intrinsic) and their temporal acoustic structure (experimentally controlled amplitude modulations versus naturally varying roughness). Thus, the present findings do not rule out a contribution of this pathway to vocal affective processing or to the affective evaluation of temporal acoustic information. Future studies independently manipulating spectral and temporal acoustic properties should help clarify their respective contributions to affective processing associated with this pathway. Several methodological considerations should be acknowledged. The block design and the absence of explicit emotional judgments during scanning (which were collected after scanning) may have limited our ability to detect emotion-related differences in neural responses. Event-related designs with controlled attentional demands could help clarify these effects. Furthermore, diffusion tractography cannot establish direct monosynaptic projections, transmission direction, or causal involvement (Jbabdi & Johansen-Berg, 2011). The relatively small sample size and limited number of stimuli also warrant caution, particularly regarding the influence of individual observations and the generalizability of the results. Future studies with larger samples, more diverse sounds, and controlled acoustic manipulations should directly test the relationships between pathway connectivity, amygdala responses, and emotional perception.

In conclusion, our findings provide new evidence for the involvement of the human auditory thalamo-amygdala pathway in the affective processing of naturalistic environmental sounds and the affective significance of their spectral properties. The results offer new insights into the function of this evolutionarily conserved pathway, pointing to its potential role in linking biologically relevant acoustic information to subjective emotional experience.

## Conflict of Interest

The authors declare no competing financial interests.

## Acknowledgments

This work was funded by the European Union. Views and opinions expressed are however those of the author(s) only and do not necessarily reflect those of the European Union or the European Research Council Executive Agency. Neither the European Union nor the granting authority can be held responsible for them. This work was supported by ERC grant (HumanSUBthreat, 101088954). This work was also supported by the Spanish Ministry of Science and Innovation project (PID2020-116311GA-I00), the predoctoral grant PRE2021-097083, the MDM-2017-07-29-20-2 María de Maeztu Center of Excellence, and the Generalitat de Catalunya SGR2025-01645.

## Notes

### Competing Interest Statement

The authors have declared no competing interest.

