## Supplemental File for "Structural connectivity of the human auditory thalamo-amygdala pathway is associated with the processing of environmental sounds and the affective relevance of their spectral properties"

**Supplementary material**

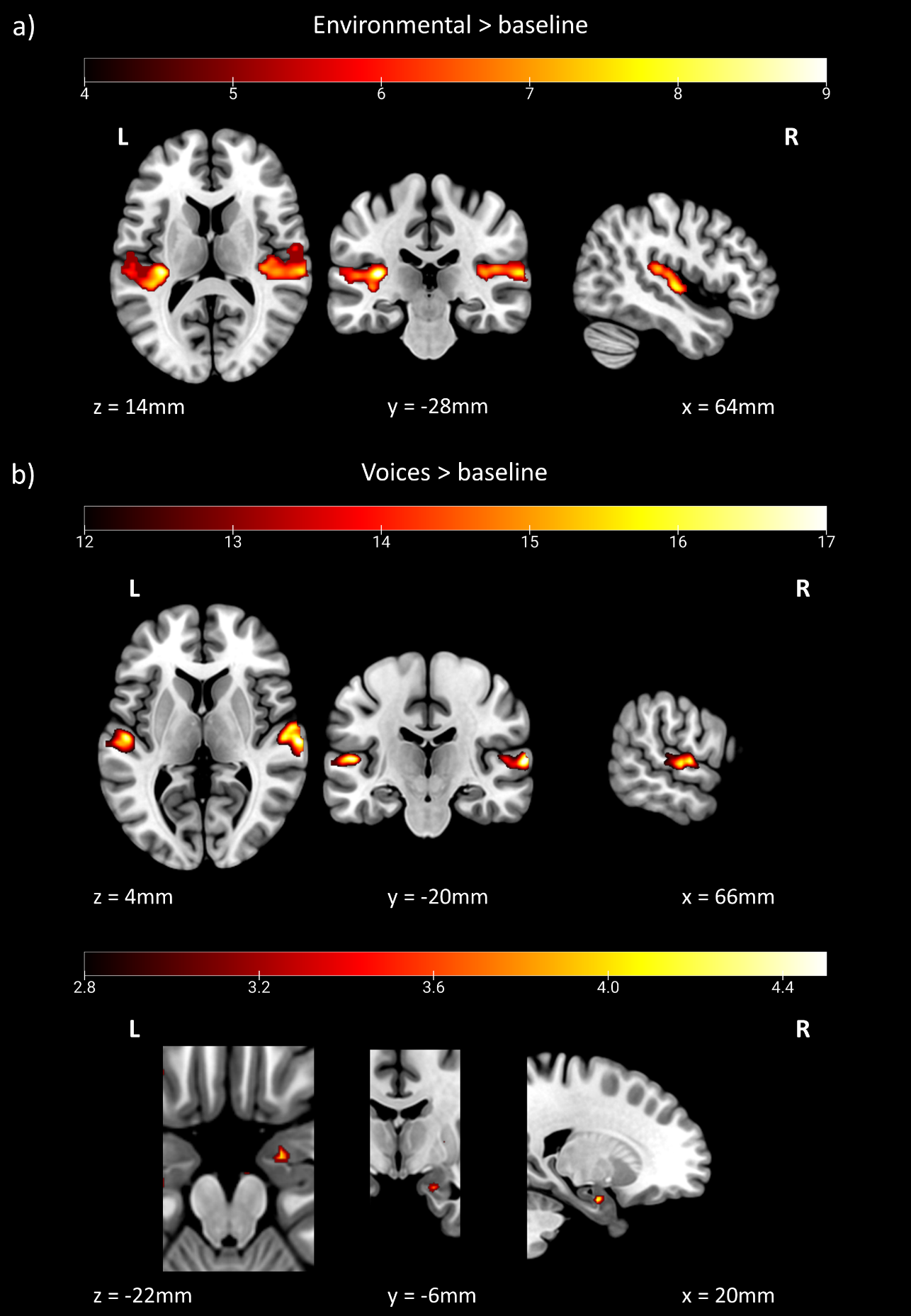

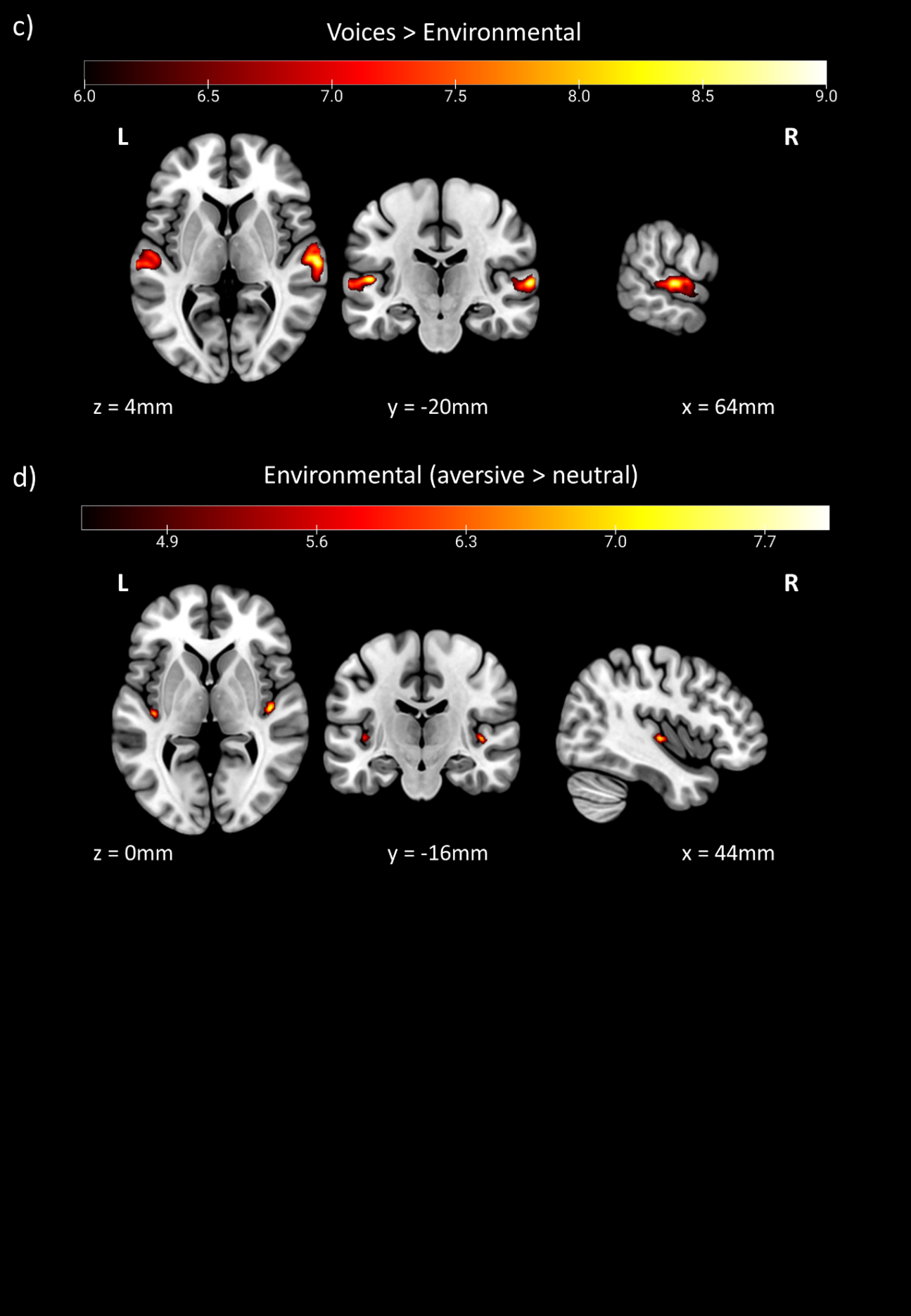

Figure S1: **Whole-brain responses for the main experimental contrasts.** a) Environmental sounds relative to baseline elicited greater responses in bilateral superior temporal gyri. b) Human vocalizations relative to baseline elicited greater responses in bilateral superior temporal gyri and right amygdala. c) Human vocalizations elicited greater responses in bilateral superior temporal gyri compared with environmental sounds, regardless of emotional content. d) Aversive environmental sounds elicited greater responses in bilateral transverse temporal gyri compared to their neutral counterparts. Statistical significance was determined at p < 0.05, whole-brain FWE-corrected. Coordinates are reported in MNI space.

Table S1: Main experimental contrasts (whole-brain analysis without covariate). Values are corrected for the whole brain volume (p < 0.05 FWE-corrected). Coordinates are reported in MNI space.

| **Area** | **xyz coordinates** | **T value** | **Size (voxels)** | **p value** |
| --- | --- | --- | --- | --- |
| **Environmental > baseline** |  |  |  |  |
| Right superior temporal gyrus | 64 -28 10 | 8.52 | 1025 | < 0.001 |
| Left superior temporal gyrus | -58 -28 14 | 5.82 | 600 | < 0.001 |
| **Voices > baseline** |  |  |  |  |
| Right superior temporal gyrus | 66 -20 6 | 17.47 | 2794 | < 0.001 |
| Left superior temporal gyrus | -66 -22 4 | 13.30 | 2825 | < 0.001 |
| Right amygdala (whole-brain unc.) | 20 -6 -22 | 4.35 | 18 | < 0.001 |
| **Environmental > Voices** |  |  |  |  |
| n.s. |  |  |  |  |
| **Voices > Environmental** |  |  |  |  |
| Right superior temporal gyrus | 64 -20 4 | 8.93 | 796 | < 0.001 |
| Left superior temporal gyrus | -66 -22 4 | 7.73 | 531 | < 0.001 |
| **Environmental (aversive > neutral)** |  |  |  |  |
| Right transverse temporal gyrus | 44 -16 0 | 7.81 | 41 | < 0.001 |
| Left transverse temporal gyrus | -40 -20 2 | 7.04 | 21 | < 0.001 |
| **Voices (aversive > neutral)** |  |  |  |  |
| n.s. |  |  |  |  |
| **(Environmental > Voices) aversive** |  |  |  |  |
| n.s. |  |  |  |  |
| **(Environmental > Voices) neutral** |  |  |  |  |
| n.s. |  |  |  |  |
| **(Voices > Environmental) aversive** |  |  |  |  |
| Right transverse temporal gyrus | 56 -16 6 | 8.84 | 413 | < 0.001 |
| Left transverse temporal gyrus | -52 -16 6 | 9.71 | 293 | < 0.001 |
| **(Voices > Environmental) neutral** |  |  |  |  |
| Right superior temporal gyrus | 64 -20 4 | 9.82 | 837 | < 0.001 |
| Left superior temporal gyrus | -60 -22 2 | 9.12 | 713 | < 0.001 |

*Association between left MGN-BLA FBC and amygdala responses to environmental sounds*

For visualization purposes only, and to illustrate the pattern underlying the significant effect identified in the SPM analysis, we defined a 6-mm-radius spherical ROI in the left amygdala, centered on the peak coordinate (−26, −10, −20), and extracted beta values for the Environmental-aversive and Environmental-neutral conditions, as well as their difference. The extracted values illustrated the negative association significant negative association between left MGN-BLA FBC and Environmental (aversive > neutral) amygdala responses (β = -0.644, p < 0.001; Figure S2). This pattern reflected associations in opposite directions for Environmental-neutral (β = 0.353, p = 0.037), and Environmental-aversive (β = -0.293, p = 0.087) sounds (Figure S2). Leave-one-participant-out (LOO) analysis showed that the association for the Environmental (aversive > neutral) contrast remained significant in all iterations (35/35 analyses, β = -0.55 to -0.68, all p < 0.001), indicating that the result was not driven by any single participant. Given that the ROI was defined based on the significant SPM contrast, these analyses are intended for illustrative purposes rather and not for independent statistical inference.

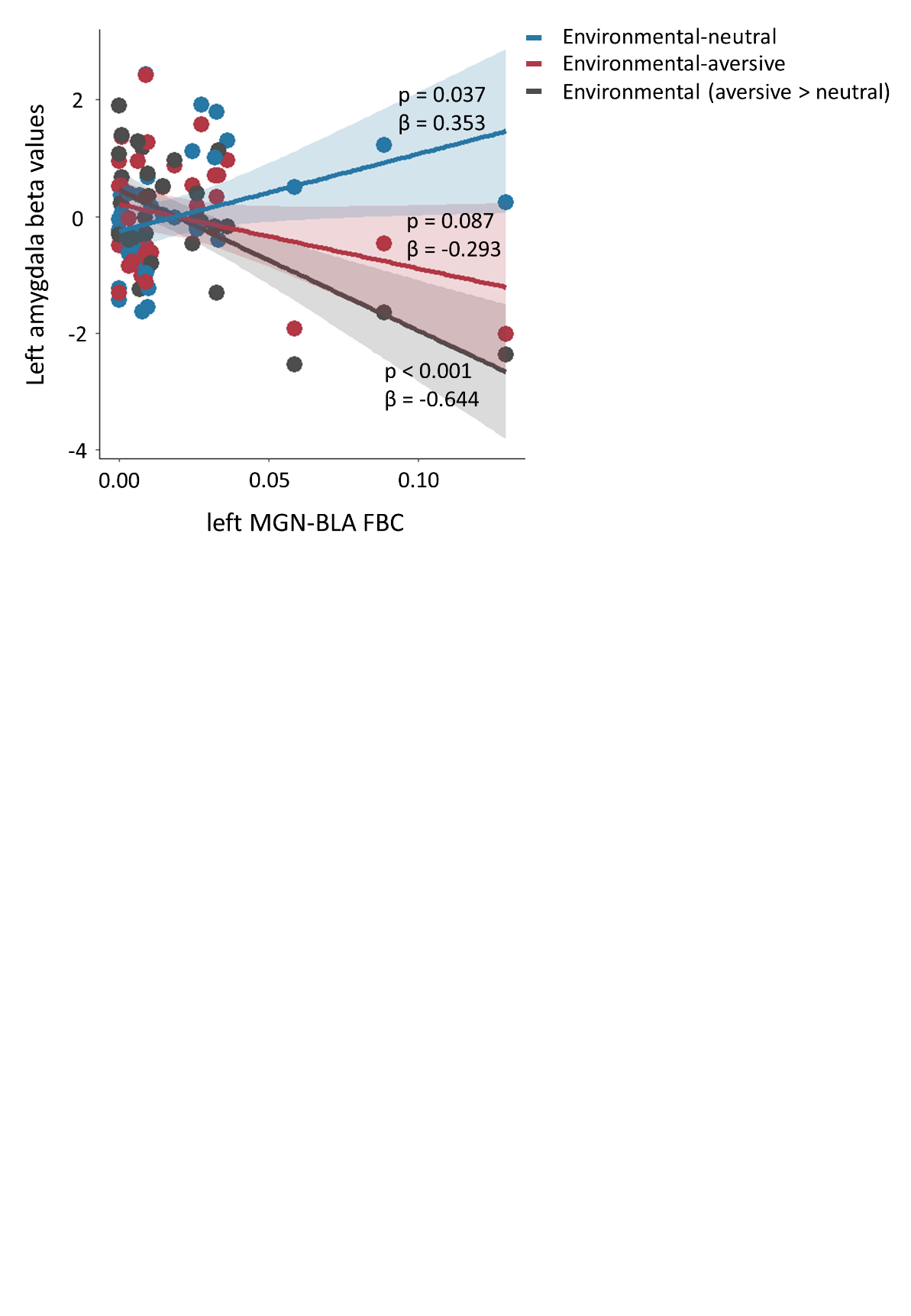

*Figure S2:* ***Association between left MGN-BLA FBC and left amygdala responses to environmental sounds.*** Scatterplots showing the relationships between left MGN-BLA FBC and amygdala beta values extracted from a 6-mm-radius spherical ROI centered on the peak coordinate (−26, −10, −20) for the Environmental-neutral condition (blue), Environmental-aversive condition (red), and the Environmental (aversive > neutral) contrast (dark grey). Solid lines represent linear regression fits and shaded areas indicate 95% confidence intervals. Standardized regression coefficients (β) and p-values are shown for each model. The association for the Environmental (aversive > neutral) contrast remained statistically significant in all 35 iterations of the leave-one-participant-out analysis.
